# Proteomic Analysis of *Aspergillus nidulans* Under Chitin Synthesis Inhibition Characterizes MpkA-dependent Energy Metabolism and Stress Signaling

**DOI:** 10.64898/2026.12.19.775351

**Authors:** Pavankumar Umashankar, JungHun Lee, Shakib N. Ejardar, Alexander G. Doan, Walker D. Huso, Ranjan Srivastava, Steven D. Harris, Mark R. Marten

**Author notes:** **Correspondence:** Mark R. Marten. These authors share first authorship (Pavankumar Umashankar, JungHun Lee).

## Abstract

Filamentous fungi can be opportunistic pathogens that pose a substantial disease burden. The cell wall is essential for fungal growth, and therefore is a promising and specific therapeutic target for antifungals. In the model fungus *Aspergillus nidulans*, MpkA is a principal regulator of cell-wall stress response, yet its role in responding to chitin synthesis inhibition is only partially understood. Here, we used proteomic and phosphoproteomic approaches to elucidate the role of MpkA under stress induced by the chitin-synthesis inhibitor polyoxin D. Proteomic analysis revealed MpkA-dependent regulation of stress signaling, chitin- and energy-metabolism, including glycolysis, tricarboxylic acid (TCA) cycle, and oxidative phosphorylation. Analysis of relevant metabolic genes, via qPCR, validated an MpkA-dependent response. Phosphoproteomic analysis further elucidated substantial MpkA-dependent stress responses in calcium signaling and the septation initiation network, along with enrichment of signaling connected to energy metabolism. Consistent with these findings, in the presence of MpkA, polyoxin D exposure increased ATP levels to 1.6-fold greater than an untreated control. Up-regulation of associated processes may support both chitin precursor supply and broader, energy-intensive stress responses. In contrast, in the absence of MpkA, polyoxin D decreased ATP levels to 0.66-fold. In addition, there is no glycolytic activation and down-regulation of TCA cycle and electron transport chain. These results imply MpkA is an important mediator of energy metabolism and stress response during polyoxin D exposure, which has implications for improved antifungal therapeutic strategies.

## 1 Introduction

Filamentous fungi occupy significant roles in biotechnology and medicine, serving both as versatile platforms for industrial biomanufacturing and as causative agents of life-threatening infections (Meyer et al., 2016, Denning, 2024). In biomanufacturing, *Aspergillus niger* and *Aspergillus oryzae* are widely utilized for the industrial production of enzymes, organic acids, and fermented products (Park et al., 2017, Cairns et al., 2018), with *A. niger* accounting for ∼99% of the global production of citric acid. *Aspergillus* spp. can also pose substantial threats to human health (Denning, 2024, Latgé and Chamilos, 2019). Worldwide, invasive fungal diseases are estimated to afflict 6.5 million individuals and cause 3.8 million deaths each year, with invasive aspergilloses affecting more than 2.1 million individuals (Denning, 2024). The dual importance of filamentous fungi, especially of the *Aspergillus* genus, in biotechnology and human disease highlights the need to elucidate the molecular mechanisms underlying their metabolism and stress adaptation, to improve both industrial productivity and clinical management of mycoses.

The fungal cell wall is an external cellular component that directly interacts with the environment and protects the fungal cell from various stresses (Garcia-Rubio et al., 2019). As such, the cell wall is vital to fungal physiology and pathogenicity. Moreover, the structural features of the fungal cell wall, which are absent in mammalian cells, provide opportunities for the development of selective antifungal agents (Hasim and Coleman, 2019). The inner core of the cell wall is composed of β-(1,3)-glucan and chitin, which are polymers of glucose and N-acetylglucosamine (GlcNAc), respectively (Gow, 2025). Echinocandins, one of four classes of antifungals currently used to treat fungal infections, inhibit β-(1,3)-glucan synthesis by targeting β-(1,3)-glucan synthase (Szymański et al., 2022, Nett and Andes, 2016). However, fungi can compensate for echinocandin-induced β-(1,3)-glucan depletion by increasing cell wall chitin content, a salvage response mediated in part by the CWI pathway (Ries et al., 2017, Walker et al., 2015, Fortwendel et al., 2009), which reduces echinocandin efficacy and highlights chitin synthesis as a complementary antifungal target.

Given the essential role of chitin in maintaining fungal cell wall integrity, chitin synthesis represents an important target for antifungal intervention (Ibe and Munro, 2021, Ruiz-Herrera and San-Blas, 2003). Among the agents that target chitin synthesis, polyoxin D is a prominent chitin synthase inhibitor that is widely used against plant fungal pathogens, such as *Rhizoctonia solani* (Suda and Kochi, 2025). In preclinical studies, it has shown efficacy against human pathogens, including *Candida albicans* and *Cryptococcus neoformans* (Becker et al., 1983). Polyoxin D is structurally similar to the chitin synthase substrate uridine diphosphate GlcNAc (UDP-GlcNAc) and competitively inhibits the essential chitin synthase ChsB of the model fungus *Aspergillus nidulans* (Endo and Misato, 1969, Tatsuno et al., 1997).

Beyond its structural role in cell wall maintenance, chitin biosynthesis is closely interconnected with central carbon metabolism (Lockhart et al., 2020, Paneque et al., 2023, Selitrennikoff et al., 1976). Chitin synthesis requires UDP-GlcNAc, which is generated through the hexosamine biosynthetic pathway (Lockhart et al., 2020, Selitrennikoff et al., 1976). This pathway branches from glycolysis at fructose-6-phosphate, diverting a portion of central carbon flux toward the production of UDP-GlcNAc. In addition to fructose-6-phosphate, the hexosamine biosynthetic pathway requires glutamine, acetyl-CoA, and UTP (Paneque et al., 2023, Ryczko et al., 2016), thereby integrating carbohydrate, amino acid, lipid, and nucleotide metabolism into the biosynthesis of chitin. Moreover, cell wall remodeling in response to stress is energetically demanding, requiring ATP and UTP for precursor synthesis, signaling, and the trafficking of cell wall enzymes (Aruanno et al., 2019, Yamada et al., 2026, Fang et al., 2013, Huang et al., 2017). Given this metabolic integration, inhibition of chitin synthesis may have consequences that extend beyond cell wall integrity, altering central carbon metabolism and cellular energy homeostasis; however, how fungi adjust metabolism and energy supply in response to chitin synthesis inhibition has not been examined.

As the terminal kinase of the cell wall integrity (CWI) signaling pathway, MpkA plays a central role in coordinating fungal responses to cell wall stress (Fujioka et al., 2007, Valiante et al., 2008, Doan et al., 2025, Dichtl et al., 2016). Specifically, MpkA is critical for resistance to diverse cell wall-perturbing agents, including micafungin, Congo red, and caffeine (Fujioka et al., 2007, Valiante et al., 2008). In addition, MpkA facilitates the formation of protective septa during echinocandin exposure by relaying signal from the CWI pathway to the septation initiation network (Doan et al., 2025). Furthermore, studies using calcofluor white (CFW), a chitin-binding agent that disrupts cell wall organization, have demonstrated MpkA phosphorylation in response to treatment (Dichtl et al., 2012), mediated in part by the CWI cell surface sensor MidA in *A. fumigatus*. Consistent with this response, deletion of *mpkA* increases susceptibility to CFW stress (Fujioka et al., 2007, Valiante et al., 2008). However, whether and how MpkA coordinates the cellular responses to direct inhibitors of chitin synthesis, such as polyoxin D, remains unknown. To address this gap, we employed a systems biology approach to characterize the global proteomic and phosphoproteomic responses associated with MpkA under chitin synthesis inhibition.

Recent advances in proteomics have enabled detailed, systems-level investigation of filamentous fungi (Kim et al., 2007, Chelius et al., 2019), and we previously established a framework for in-depth proteomic investigation of *A. nidulans* (Lee et al., 2026). Using this framework, in this work we investigated the role of MpkA in regulating proteome- and phosphoproteome-wide responses to polyoxin D stress. Proteomic analysis revealed MpkA-dependent alterations in chitin metabolism, glycolysis, tricarboxylic acid (TCA) cycle, and oxidative phosphorylation under polyoxin D stress. Phosphoproteomic analysis revealed MpkA-dependent phosphorylation changes in calcium signaling and septation initiation network (SIN) pathways, along with enrichment of ATP metabolism and broader, energy-intensive processes. Consistent with these changes, ATP levels rose in the presence of MpkA but fell in its absence, identifying MpkA as a mediator of energy homeostasis during chitin synthesis inhibition.

## 2 Materials and Methods

### Strains and Culture

*Aspergillus nidulans* strains FGSC A1405 (*pyrG^Af^; pyrG89; wA3; argB2; ΔnkuA^ku70^::argB pyroA4; sE15 nirA14 chaA1 fwA1*) and FGSC A1404 (*ΔmpkA::pyrG^Af^; pyrG89; wA3; argB2; ΔnkuA^ku70^::argB pyroA4; sE15 nirA14 chaA1 fwA1*) were obtained from the Fungal Genetics Stock Center (FGSC; Manhattan, KS, USA) (McCluskey et al., 2010, De Souza et al., 2013). These strains were cultured according to a previously described procedure (Chelius et al., 2019). To collect spores, the strains were grown on MAGV-S agar for 3 days at 28 °C. This medium was composed of 20 g/L malt extract, 20 g/L agar, 20 g/L glucose, 2 g/L peptone, 308 g/L sucrose, 0.1% (v/v) Hutner’s trace elements, and 0.1% (v/v) vitamin solution (McCluskey et al., 2010). For seed cultures, 10⁷ spores were inoculated into 50 mL of YGV medium (pH 3.3) in 250 mL Erlenmeyer flasks; the YGV medium was made up of 5 g/L yeast extract, 20 g/L glucose, 0.1% Hutner’s trace elements, and 0.1% vitamin solution. The flasks were shaken at 250 rpm and 30 °C for 12 h. The whole seed culture was then transferred to 1.2 L of YGV medium in a 2.8 L Fernbach flask and grown for an additional 20 h.

### Polyoxin D Treatment

After the 20 h scale-up cultivation, the culture broth was dispensed in 50 mL portions into 250 mL Erlenmeyer flasks, and polyoxin D (A2B Chem, San Diego, CA, USA) was added to give a final concentration of 2 µM. The treated cultures continued to be incubated at 30 °C with agitation at 250 rpm. Samples for whole-proteome and phosphoproteome analysis were taken 10 min post-treatment, and further samples for whole-proteome, qPCR, and ATP assay analyses were harvested at 2 h.

### Proteomics and Phosphoproteomics Sample Preparation

Samples for proteomics were prepared following previously described protocols (Lee et al., 2026). The fungal biomass was separated from the culture broth by filtration through Miracloth, rinsed with deionized water, flash-frozen in liquid nitrogen, and kept at −80 °C until proteins were extracted. The frozen biomass was ground with a mortar and pestle and then combined with an equal volume of TNE buffer (20 mM Tris-HCl, pH 7.4; 150 mM NaCl; 2 mM EDTA). This mixture was rotated at 15 rpm and 4 °C for 10 min, after which it was centrifuged at 10,000 g and 4 °C for 10 min. Protein concentration in the collected supernatant was determined with a bicinchoninic acid (BCA) assay (Pierce, Rockford, IL, USA).

Each sample, comprising 500 µg of protein, was processed by filter-aided sample preparation (FASP) (Chelius et al., 2019, Lee et al., 2026, Wiśniewski et al., 2009). Proteins were first precipitated by mixing the TNE extract with five volumes of ice-cold acetone. The resulting pellet was washed two times with 500 µL of ice-cold acetone, each time centrifuging at 15,000 rpm and 4 °C for 15 min. Following air-drying, the pellet was resuspended in 1.25 mL of denaturation buffer (8 M urea, 8 mM TCEP-HCl, and 100 mM ammonium bicarbonate) and incubated at 37 °C for 1 h.

The sample was then split into three portions, and each portion was loaded onto a 0.5 mL Amicon Ultra centrifugal filter with a 3 kDa molecular weight cutoff (MilliporeSigma, MA, USA). The filters were spun at 14,000 g for 15 min at room temperature, and the flow-through was discarded. Each filter then received 400 µL of alkylation buffer (8 M urea, 50 mM iodoacetamide [IAA], and 100 mM ammonium bicarbonate). Alkylation proceeded for 1 h at room temperature in the dark, and the filters were then centrifuged at 14,000 g for 15 min at room temperature. Subsequently, 50 µL of 500 mM DTT was applied to each filter, and the centrifugation step was repeated under the same conditions. The material retained on the filters was washed four times with 400 µL of 50 mM ammonium bicarbonate, each wash followed by centrifugation at 14,000 g for 15 min at room temperature. The retained proteins were recovered and quantified by BCA. Digestion was performed with Trypsin/Lys-C (Promega, WI, USA) at an enzyme-to-protein ratio of 2% (w/w) for 18 h at 37 °C, and was stopped by adding trifluoroacetic acid to a final concentration of 0.1% (v/v).

Peptide desalting was carried out on a 30 mg HLB cartridge (Waters, MA, USA). The cartridge was first conditioned with 1 mL of acetonitrile containing 0.1% formic acid and then equilibrated with 0.1% formic acid in three 1 mL washes. After the peptide sample was applied, the cartridge was washed three times with 1 mL of 0.1% formic acid. Elution was performed with sequential 100 µL fractions of acetonitrile at 40%, 60% (applied twice), 80%, and 100%. The collected eluates were dried in a SpeedVac and stored at −80 °C until analysis.

For phosphoproteomic analysis, phosphopeptides were enriched from the desalted peptides with the High-Select TiO₂ Phosphopeptide Enrichment Kit (Thermo Scientific, MA, USA), following the manufacturer’s instructions and the previously reported protocol (Lee et al., 2026). The eluates were dried in a SpeedVac and stored at −80 °C until analysis.

### LC/MS Analysis for Proteomics and Phosphoproteomics

For every analysis, 1 μg of peptides (2 μL) was injected after dissolving the peptides at 0.5 μg/μL in 0.1% formic acid in 2% acetonitrile. LC-MS/MS was carried out at the Molecular Characterization and Analysis Complex (MCAC), University of Maryland, Baltimore County (UMBC), on a timsTOF Pro 2 mass spectrometer interfaced with a nanoElute LC system (both Bruker, MA, USA). Peptides were separated on a PepSep C18 column (15 cm × 75 μm, 1.9 μm particles; Bruker, MA, USA) held at 50 °C, using an 18 min linear gradient of 5–30% acetonitrile in 0.1% formic acid, after which the acetonitrile concentration was rapidly raised to 95%. Whole-proteome DIA-PASEF analysis used a partly modified version of our previous method (Lee et al., 2026). The acquisition scheme was set at 8 PASEF ramps with 14-16 MS/MS windows, for a cycle time of 0.95 s. Window placement was guided by the ion mobility and charge state distribution of doubly charged precursors in DDA-PASEF data. For phosphoproteome DIA-PASEF analysis, the ion mobility windows were optimized with py_diAID and covered 99.72% of precursor ions (Skowronek et al., 2022). The method spanned an m/z range of 306.2-1549.8 and an ion mobility range of 0.70-1.60 V·s·cm⁻² (**Supplementary Table S1**). Collision energy was ramped linearly with ion mobility: 20 eV at 0.60 V·s·cm⁻², 25 eV at 0.85, 54 eV at 1.17, and 60 eV at 1.50 V·s·cm⁻². Through the MassIVE partner repository, the mass spectrometry proteomics data were deposited in the ProteomeXchange Consortium with the dataset identifier MSV000104493 (Deutsch et al., 2026, Wang et al., 2018).

### Proteome and Phosphoproteome Data Analysis

DIA-PASEF data were analyzed using DIA-NN (version 1.9.1) against the *A. nidulans* UniProt proteome (UP000000560) (Demichev et al., 2020, Consortium, 2025). Methionine oxidation and protein N-terminal acetylation were set as variable modifications, while cysteine carbamidomethylation was specified as a fixed modification. For the phosphoproteome data, phosphorylation of serine, threonine, and tyrosine was additionally included as a variable modification. A mass tolerance of 15 ppm was applied, and up to three variable modifications and two missed cleavages were allowed. The false discovery rate (FDR) was set at 1%. Protein and gene annotations were retrieved from FungiDB, KEGG, and UniProt (Consortium, 2025, Kanehisa et al., 2025, Kanehisa et al., 2022, Kanehisa and Sato, 2020, Stajich et al., 2012).

### Statistical and Gene Ontology Analysis

Perseus (version 2.1.3.0) and Python were used to process the proteomics and phosphoproteomics data (Tyanova et al., 2016). Quantitative analysis was based on label-free quantification (LFQ) intensities. Strain-matched polyoxin D (+) and polyoxin D (-) samples were compared pairwise using Student’s *t*-tests, and proteins or phosphosites with *p* < 0.05 were considered differentially expressed or differentially phosphorylated. Of these, those with a fold change ≥ 2 or ≤ 0.5 were classified as strongly regulated, and all others as weakly regulated. Gene Ontology (GO) enrichment analysis of the differentially regulated phosphosites was carried out using the Gene Ontology Resource (https://geneontology.org/), and GO terms with a false discovery rate (FDR) < 0.05 were regarded as significantly enriched (Ashburner et al., 2000, Consortium, 2026, Thomas et al., 2022).

### Quantitative PCR (qPCR)

For qPCR, biomass from three biological replicates was collected 2 h after drug treatment, in the same way as for the proteomics samples. The biomass was ground in liquid nitrogen with a mortar and pestle, and total RNA was extracted from 100 mg of the ground material using the RNeasy Plus Universal Kit (QIAGEN, Venlo, Netherlands). Complementary DNA (cDNA) was then synthesized from 2 μg of total RNA with the High-Capacity cDNA Reverse Transcription Kit (Applied Biosystems, MA, USA). qRT-PCR was run on a CFX96 Real-Time PCR System (Bio-Rad, CA, USA) with PowerUp SYBR Green Master Mix (Applied Biosystems, MA, USA) and the primers listed in **Supplementary Table S2**. The amplification program consisted of 40 cycles of denaturation at 95 °C for 15 s followed by annealing and extension at 60 °C for 1 min. For normalization, the histone H2B gene served as the reference gene.

### ATP Assay

For ATP measurements, cultures were grown in triplicate, treated with polyoxin D, and harvested at the same time point as the proteomics samples. ATP measurements were taken using BacTiter-Glo Microbial Cell Viability Assay (Promega, WI, USA) in accordance with manufacturer’s instructions. 100 µL of culture and 100 µL of cell-free culture media (for blank measurements) were transferred to wells in white, opaque-walled 96-well plate. 100 µL of BacTiter-Glo Reagent was added to each well and plate was gently shaken for 30 s on an orbital shaker. Following a 5 min incubation period, luminosity measurements were obtained in BioTek Synergy H1 microplate reader (Agilent, CA, USA). Luminosity readings for the blank were subtracted from luminosity readings of the control and drug treatment samples. Luminosity values were then normalized to biomass by dividing with dry cell weight (DCW) measurements.

## 3 Results

### 3.1 Proteome and Phosphoproteome Profiling in Response to Polyoxin D and MpkA Signaling

To elucidate the role of the cell wall stress-response kinase MpkA under chitin synthesis inhibition, we grew *mpkA* (+) and *mpkA* (-) strains with and without polyoxin D. Both strains were grown for 20 h and then exposed to 2 µM polyoxin D, while untreated cultures served as controls. Since our earlier work showed that MpkA phosphorylation plateaus about 10 min after induction of cell-wall stress (Chelius et al., 2020), we harvested biomass at this timepoint for phosphoproteome analysis, together with whole-proteome analysis to capture early changes. In addition, we collected biomass after 2 h of treatment to assess later changes in protein expression via whole-proteome analysis.

To capture global alterations in protein abundance and phosphorylation under polyoxin D perturbation, we carried out discovery proteomics with data-independent acquisition–parallel accumulation–serial fragmentation (DIA-PASEF) as we have described previously (Lee et al., 2026). Across samples from the 10 min timepoint, 4,327 proteins were uniquely identified (**Supplementary Figure S1A** and **Supplementary Table S3**). On average, for *mpkA* (+), we detected 4,064 and 4,090 proteins with and without polyoxin D, respectively; for *mpkA* (-), we detected 4,006 and 4,093 proteins (**Supplementary Figure S1A**). The number of proteins identified per experimental group ranged from 4,206 to 4,224 (**Supplementary Figure S1B**). Out of the 4,327 total proteins, 4,047 (∼94%) were shared across all conditions. For *mpkA* (+), 57 proteins were uniquely identified without polyoxin D and 55 with it. For *mpkA* (-), 81 were unique to the no-drug condition and 46 to the polyoxin D condition.

Across samples from the 2 h timepoint, 4,282 proteins were uniquely identified (**Supplementary Figure S2A** and **Supplementary Table S3**). On average, for the *mpkA* (+) strain, we detected 3,853 and 3,932 proteins, with and without polyoxin D, respectively; for *mpkA* (-), we detected 3,950 and 4,022 proteins (**Supplementary Figure S2A**). The number of proteins identified per experimental group ranged from 4,057 to 4,174 (**Supplementary Figure S2B)**. Out of the 4,282 total proteins, 3,881 (∼91%) were shared across all conditions. For *mpkA* (+), 119 proteins were uniquely identified without polyoxin D and 72 with it. For *mpkA* (-), 92 were unique to the no-drug condition and 31 to the polyoxin D condition.

Furthermore, 3,977 phosphorylated residues (phosphosites) were uniquely identified across samples from the 10 min timepoint (**Supplementary Figure S2C** and **Supplementary Table S4**). On average, in *mpkA* (+), we detected 2,316 and 2,532 phosphosites with and without polyoxin D, respectively; in *mpkA* (-), we detected 2,832 and 2,466 (**Supplementary Figure S2C**). The number of phosphosites identified per experimental group ranged from 2,945 to 3,483 (**Supplementary Figure S2D**). Out of the 3,977 total phosphosites, 2,404 (∼60%) were shared across all conditions. In *mpkA* (+), 451 phosphosites were uniquely identified without polyoxin D and 254 with it. In *mpkA* (-), 211 were unique to the no-drug condition and 617 to the polyoxin D condition.

### 3.2 Changes in Protein Abundance and Phosphorylation in Response to Polyoxin D and MpkA Signaling

To assess changes in protein expression under polyoxin D stress, we identified differentially expressed proteins (DEPs), defined as proteins with statistically significant (p < 0.05) expression changes between polyoxin D (+) and polyoxin D (-) conditions in the same strain (**Supplementary Table S5**). We further classified DEPs as weakly differential (|log_2_(fold change)| < 1) or strongly differential (|log_2_(fold change)| ≥ 1). From the 10 min timepoint, we identified 925 DEPs for *mpkA* (+): 746 up-regulated (36 strongly and 710 weakly differential) and 179 down-regulated (10 strongly and 169 weakly differential) (**Supplementary Figure S3**). For *mpkA* (-), we identified 507 DEPs: 359 up-regulated (20 strongly and 339 weakly differential) and 148 down-regulated (16 strongly and 132 weakly differential).

From the 2 h timepoint, we identified 720 DEPs for *mpkA* (+): 416 up-regulated (33 strongly and 383 weakly differential) and 304 down-regulated (67 strongly and 237 weakly differential) (**Figure 1A**). For *mpkA* (-), we identified 374 DEPs: 126 up-regulated (5 strongly and 121 weakly differential) and 248 down-regulated (30 strongly and 218 weakly differential). Of meaningful note, nearly twice as many proteins changed expression significantly for *mpkA* (+) than for *mpkA* (-) (720 vs. 374), and strongly regulated proteins were almost three-fold more numerous (100 vs. 35), indicating that MpkA substantially modulates the proteome under polyoxin D stress.

**Figure 1.**
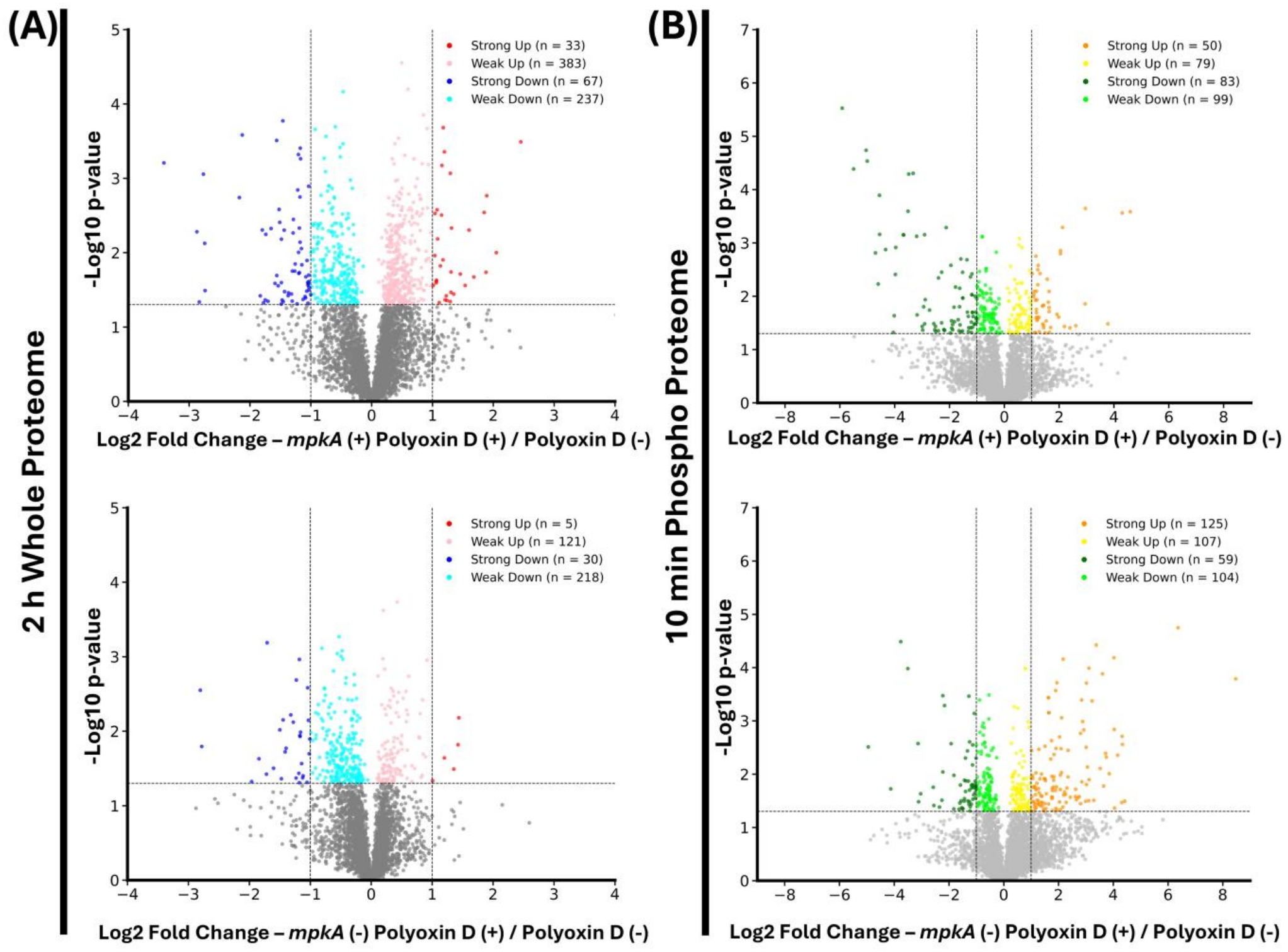
Differential expression and phosphorylation analysis across all conditions (n = 3 for each condition). **(A)** Volcano plot analyses of differentially expressed proteins (DEPs) from 2 h timepoint, comparing polyoxin D (+) to polyoxin D (-) in *mpkA* (+) (top) and *mpkA* (-) (bottom). **(B)** Volcano plot analyses of differentially phosphorylated phosphosites (DPPs) from 10 min timepoint, comparing polyoxin D (+) to polyoxin D (-) in *mpkA* (+) (top) and *mpkA* (-) (bottom).

We defined differentially phosphorylated phosphosites (DPPs) (**Supplementary Table S6**) and their regulation strength using the same significance and fold-change cut-offs as for DEPs. For *mpkA* (+), we identified 311 DPPs: 129 up-regulated (50 strongly and 79 weakly differential) and 182 down-regulated (83 strongly and 99 weakly differential) (**Figure 1B**). For *mpkA* (-), we identified 395 DPPs: 232 up-regulated (125 strongly and 107 weakly differential) and 163 down-regulated (59 strongly and 104 weakly differential). The greater number of DPPs for *mpkA* (-) than for *mpkA* (+) (395 vs. 311), especially up-regulated phosphosites (232 vs 129), could indicate that the cell activates a broader array of alternative phosphorylation changes in response to polyoxin D stress to compensate for the loss of the critical CWI kinase. This is also supported by the observation that 320 phosphosites were detected uniquely in polyoxin D treated *mpkA* (-) strain (**Supplementary Figure S2D**), compared to 53 sites in polyoxin D treated *mpkA* (+) strain.

### 3.3 Polyoxin D- and MpkA-dependent Upregulation of Central Metabolism

To assess the global metabolic alterations during polyoxin D stress, we mapped differentially expressed proteins (DEPs) from the 2 h timepoint onto metabolic pathways using KEGG Mapper (Kanehisa et al., 2022, Kanehisa and Sato, 2020). All fold-change values for proteins in polyoxin D treated samples are reported in comparison to the untreated control for the same strain. Gene names were assigned according to annotations in FungiDB, KEGG, and UniProt (Consortium, 2025, Kanehisa et al., 2025, Stajich et al., 2012). Since polyoxin D inhibits chitin synthesis, we examined chitin metabolism and its interconnected pathways in central energy metabolism: glycolysis, pentose phosphate pathway, TCA cycle, electron transport chain (ETC), and ATP synthesis (**Figure 2** and **Table 1**) (Lagorce et al., 2002, Chandel, 2021, Brauer et al., 2023, Fang et al., 2013).

**Figure 2.**
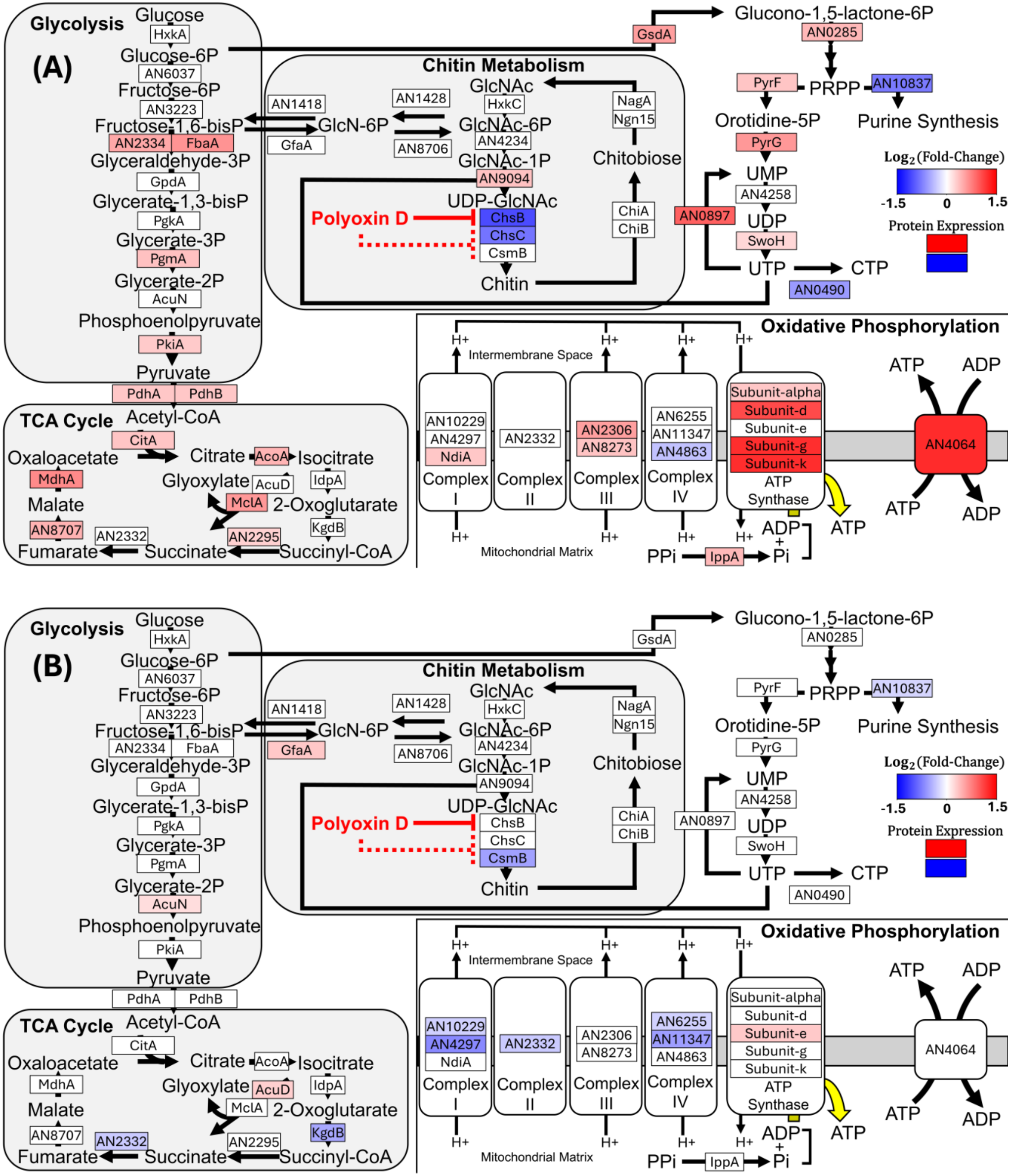
Pathway diagram of DEPs illustrating alterations in chitin metabolism, nucleotide synthesis, and central energy metabolism (n = 3 for each condition). **(A)** 2 h DEPs in *mpkA* (+) polyoxin D (+) vs polyoxin D (-). **(B)** 2 h DEPs in *mpkA* (-) polyoxin D (+) vs polyoxin D (-).

**Table 1.** Differentially expressed proteins (DEPs) illustrating alterations in chitin metabolism, nucleotide synthesis, and central energy metabolism in *mpkA* (+) polyoxin D (+) vs polyoxin D (-) and in *mpkA* (-) polyoxin D (+) vs polyoxin D (-). Fold change values for each comparison are listed. Proteins with ‘N/A’ in fold change column were not significantly altered in that specific comparison.

| **Gene Name** | **Protein Name** | **Protein Description** | ***mpkA* (+) Fold Change** | ***mpkA* (-) Fold Change** |
|---|---|---|---|---|
| **Chitin Metabolism** |  |  |  |  |
| AN2523 | ChsB | Chitin synthase | 0.48 | N/A |
| AN4566 | ChsC | Chitin synthase | 0.57 | N/A |
| AN9094 | AN9094 | UDP-GlcNAc diphosphorylase | 1.28 | N/A |
| AN6317 | CsmB | Chitin synthase | N/A | 0.68 |
| AN10709 | GfaA | Glutamine-fructose-6-phosphate transaminase | N/A | 1.25 |
| **Pentose Phosphate Pathway** |  |  |  |  |
| AN2981 | GsdA | Glucose-6-phosphate 1-dehydrogenase | 1.48 | N/A |
| AN0285 | AN0285 | 6-Phosphogluconolactonase | 1.34 | N/A |
| **Pyrimidine Synthesis** |  |  |  |  |
| AN5884 | PyrF | Orotate phosphoribosyltransferase | 1.27 | N/A |
| AN6157 | PyrG | Orotidine-5'-phosphate decarboxylase | 1.52 | N/A |
| AN8216 | SwoH | Nucleoside-diphosphate kinase | 1.18 | N/A |
| AN0897 | AN0897 | Nucleoside triphosphate pyrophosphatase | 1.91 | N/A |
| AN0490 | AN0490 | Cytidine triphosphate synthase | 0.66 | N/A |
| **Purine Synthesis** |  |  |  |  |
| AN10837 | AN10837 | Amidophosphoribosyltransferase | 0.58 | 0.84 |
| **Glycolysis** |  |  |  |  |
| AN2334 | AN2334 | Fructose-bisphosphate aldolase | 1.42 | N/A |
| AN2875 | FbaA | Fructose-bisphosphate aldolase | 1.55 | N/A |
| AN3059 | PgmA | Phosphoglycerate mutase | 1.29 | N/A |
| AN5210 | PkiA | Pyruvate kinase | 1.24 | N/A |
| AN5746 | AcuN | Enolase | N/A | 1.15 |
| **Pyruvate Oxidation** |  |  |  |  |
| AN6708 | PdhA | Pyruvate dehydrogenase E2 component | 1.26 | N/A |
| AN5162 | PdhB | Pyruvate dehydrogenase E1-alpha component | 1.26 | N/A |
| **Tricarboxylic Acid (TCA) Cycle** |  |  |  |  |
| AN8275 | CitA | Citrate synthase | 1.26 | N/A |
| AN5525 | AcoA | Aconitate hydratase | 1.36 | N/A |
| AN8755 | MclA | Methylisocitrate lyase | 1.52 | N/A |
| AN2295 | AN2295 | Succinyl-CoA synthetase alpha subunit | 1.21 | N/A |
| AN8707 | AN8707 | Fumarate hydratase | 1.37 | N/A |
| AN6717 | MdhA | Malate dehydrogenase | 1.61 | N/A |
| AN5634 | AcuD | Isocitrate lyase | N/A | 1.22 |
| AN3466 | KgdB | 2-Oxoglutarate dehydrogenase E2 component | N/A | 0.70 |
| AN2332 | AN2332 | Succinate dehydrogenase subunit | N/A | 0.81 |
| **Oxidative Phosphorylation** |  |  |  |  |
| AN5629 | NdiA | NADH-quinone oxidoreductase subunit | 1.26 | N/A |
| AN2306 | AN2306 | Ubiquinol-cytochrome-c reductase subunit | 1.48 | N/A |
| AN8273 | AN8273 | Ubiquinol-cytochrome-c reductase subunit | 1.28 | N/A |
| AN4863 | AN4863 | Cytochrome c oxidase subunit | 0.78 | N/A |
| AN1523 | AN1523 | ATP synthase subunit - alpha | 1.26 | N/A |
| AN6631 | AN6631 | ATP synthase subunit - d | 2.10 | N/A |
| AN0943 | AN0943 | ATP synthase subunit - g | 2.34 | N/A |
| AN11543 | AN11543 | ATP synthase subunit - k | 2.36 | N/A |
| AN2968 | IppA | Inorganic pyrophosphatase | 1.33 | N/A |
| AN4064 | AN4064 | ADP/ATP carrier protein | 2.49 | N/A |
| AN10229 | AN10229 | NADH dehydrogenase complex component | N/A | 0.82 |
| AN4297 | AN4297 | NADH dehydrogenase complex component | N/A | 0.62 |
| AN2332 | AN2332 | Succinate dehydrogenase subunit | N/A | 0.81 |
| AN6255 | AN6255 | Cytochrome c oxidase subunit | N/A | 0.83 |
| AN11347 | AN11347 | Cytochrome c oxidase subunit | N/A | 0.67 |
| AN11303 | AN11303 | ATP synthase subunit - e | N/A | 1.25 |

In the *mpkA* (+) strain, polyoxin D strongly decreased the protein abundance of chitin synthases ChsB (AN2523) and ChsC (AN4566), the direct targets of the drug (**Figure 2A** and **Table 1**) (Tatsuno et al., 1997, Fukuda et al., 2009, Fujiwara et al., 2000). In contrast, enzymes leading to the synthesis of uridine diphosphate N-acetylglucosamine (UDP-GlcNAc), the chitin synthase substrate, were increased in abundance (**Figure 2A** and **Table 1**). Since polyoxin D competes with UDP-GlcNAc for the chitin synthase active site, increasing the capacity to produce UDP-GlcNAc might represent a mechanism to out-compete the drug (Endo and Misato, 1969, Tatsuno et al., 1997). Enzymes with increased abundance included UDP-GlcNAc diphosphorylase (AN9094) in chitin metabolism (de Groot et al., 2009), glucose-6-phosphate 1-dehydrogenase (GsdA/AN2981) and 6-phosphogluconolactonase (AN0285) in the pentose phosphate pathway (Flipphi et al., 2009, Martins et al., 2013), and orotate phosphoribosyltransferase (PyrF/AN5884), orotidine-5’-phosphate decarboxylase (PyrG/AN6157), and nucleoside-diphosphate kinase (SwoH/AN8216) in pyrimidine synthesis (**Figure 2A** and **Table 1**) (Aleksenko et al., 1999, de Ruiter-Jacobs et al., 1989, Lin et al., 2003, Raimi et al., 2020).

As further evidence for the increased capacity to produce UDP-GlcNAc, the cell displayed selectivity in upregulating synthesis of UTP, a precursor to UDP-GlcNAc, by downregulating the conversion of UTP to cytidine triphosphate (CTP) and the synthesis of purine nucleotides (UTP is a pyrimidine nucleotide). Specifically, CTP synthase (AN0490), which converts UTP to CTP (David et al., 2008), and amidophosphoribosyltransferase (AN10837), which synthesizes the purine nucleotide precursor ribosylamine-5-phosphate, decreased in abundance (**Figure 2A** and **Table 1**).

Glycolysis supports chitin synthesis by generating fructose-6P, which is converted to glucosamine-6P (GlcN-6P) and utilized in chitin metabolism (Lagorce et al., 2002, Chandel, 2021). Polyoxin D upregulated glycolysis in *mpkA* (+) (**Figure 2A** and **Table 1**). Specifically, the abundance of fructose-bisphosphate aldolases (AN2334 and FbaA/AN2875), phosphoglycerate mutase (PgmA/AN3059), and pyruvate kinase (PkiA/AN5210) increased (Flipphi et al., 2009, Roumelioti et al., 2010, Masuo et al., 2010, de Graaff et al., 1988). Downstream of glycolysis, pyruvate oxidation converts the glycolysis end-product pyruvate to acetyl-CoA (Forsberg et al., 2020). Apart from being utilized in TCA cycle, acetyl-CoA is also utilized in chitin synthesis to generate n-acetyl-glucosamine-6P (GlcNAc-6P) from glucosamine-6P (GlcN-6P) (Lagorce et al., 2002). Pyruvate oxidation was also upregulated (**Figure 2A** and **Table 1**). Specifically, pyruvate dehydrogenase E2 component PdhA (AN6708) and E1-alpha component PdhB (AN5162) each increased in abundance (Sato et al., 2009, Payton et al., 1977).

The tricarboxylic acid (TCA) cycle oxidizes acetyl-CoA to generate reduced electron carriers, NADH and FADH_2_, that are utilized in oxidative phosphorylation to generate the majority of the cell’s ATP pool (Martínez-Reyes and Chandel, 2020, Marcet-Houben et al., 2009). TCA cycle enzymes citrate synthase (CitA/AN8275), aconitate hydratase (AcoA/AN5525), methylisocitrate lyase (MclA/AN8755), succinyl-CoA synthetase alpha subunit (AN2295), fumarate hydratase (AN8707), and malate dehydrogenase (MdhA/AN6717) all increased in abundance (**Figure 2A** and **Table 1**) (Flipphi et al., 2009, Murray and Hynes, 2010, Oberegger et al., 2002, Brock et al., 2001).

The observed changes in glycolysis and the TCA cycle were accompanied by alterations in oxidative phosphorylation, which utilizes the reducing equivalents generated by these pathways (Chandel, 2021, Martínez-Reyes and Chandel, 2020, Marcet-Houben et al., 2009). Specifically, we observed that components of the electron transport chain (ETC) and ATP synthesis were upregulated by polyoxin D in *mpkA* (+) (**Figure 2A** and **Table 1**). In the ETC, NADH-quinone oxidoreductase subunit NdiA (AN5629) and the ubiquinol-cytochrome-c reductase subunits AN2306 and AN8273 increased in abundance (Sato et al., 2009, Dinamarco et al., 2010, Oh et al., 2010). In ATP synthesis, inorganic pyrophosphatase (IppA/AN2968) and ATP synthase subunits alpha (AN1523), d (AN6631), g (AN0943), and k (AN11543) increased in abundance (Sato et al., 2009, Pusztahelyi et al., 2011). Additionally, ADP/ATP carrier protein (AN4064) was substantially increased in abundance (**Figure 2A** and **Table 1**) (Freitas et al., 2011). ADP/ATP carrier proteins promote ATP synthesis and utilization by importing ADP into the mitochondrial matrix and exporting ATP out of the mitochondria (Mavridou et al., 2022). These findings indicate that in addition to upregulating glycolysis and pyruvate oxidation to supply metabolites for chitin synthesis, the cells also increase their capacity for ATP synthesis and utilization in response to polyoxin D stress, potentially to support energetic requirements for a broader stress response.

It is noteworthy that the metabolic changes described appear to be MpkA-dependent, as these pathways are not significantly altered in the *mpkA* (-) strain (**Figure 2B** and **Table 1**). In chitin metabolism, the abundance of ChsB and ChsC were no longer significantly changed, whereas a different chitin synthase, CsmB (AN6317) (Takeshita et al., 2006), was weakly decreased in abundance (**Figure 2B** and **Table 1**). Most enzymes involved in UDP-GlcNAc biosynthesis showed no significant changes in abundance, except for glutamine-fructose-6-phosphate transaminase (GfaA/AN10709). GfaA, which catalyzes the formation of glucosamine-6-phosphate (GlcN-6-P), a precursor of UDP-GlcNAc, exhibited increased abundance (Ram et al., 2004). Similarly, the only glycolytic change was an increase in enolase (AcuN/AN5746) to 1.15-fold (Flipphi et al., 2009) (**Figure 2B** and **Table 1**).

In *mpkA* (-), the TCA cycle and ETC were weakly downregulated (**Figure 2B** and **Table 1**). In the TCA cycle, 2-oxoglutarate dehydrogenase E2 component (KgdB/AN3466) and succinate dehydrogenase subunit (AN2332) decreased in abundance (Flipphi et al., 2009). Succinate dehydrogenase (AN2332) also functions in the ETC, where the downregulated proteins additionally included the NADH dehydrogenase complex components AN10229 and AN4297, and the cytochrome c oxidase subunits AN6255 and AN11347 (**Figure 2B** and **Table 1**).

To confirm these observations made via proteomic analysis, we performed qPCR to assess transcription levels of selected genes under the same experimental conditions. Consistent with the proteomic data, polyoxin D treatment led to significantly higher expression of genes in UTP synthesis, *pyrF* (AN5884) and *pyrG* (AN6157), and in ATP synthesis, the ATP synthase catalytic subunit beta (AN2315) (Oh et al., 2010, Aleksenko et al., 1999, de Ruiter-Jacobs et al., 1989) (**Figure 3**). Expression increased significantly in *mpkA* (+), but not in *mpkA* (-), with transcript levels increasing to 1.75-, 2.04-, and 2.37-fold of the untreated control, respectively (**Figure 3** and **Supplementary Table S7**). In *mpkA* (-), polyoxin D instead altered the expression of genes in chitin metabolism: chitin synthase *chsB* increased to 1.56-fold (Fukuda et al., 2009), hexosaminidase *nagA* (AN1502) decreased to 0.70-fold (Kim et al., 2002), and glucosamine-6-phosphate deaminase (AN1418) increased to 1.38-fold (Szilágyi et al., 2013) (**Figure 3** and **Supplementary Table S7**). However, these transcript-level changes did not translate into changes in protein abundance in *mpkA* (-) (**Figure 2B** and **Table 1**). Together, our proteomic and qPCR results indicate that MpkA mediates regulation of chitin metabolism, UTP synthesis, and central energy metabolism under polyoxin D stress.

**Figure 3.**
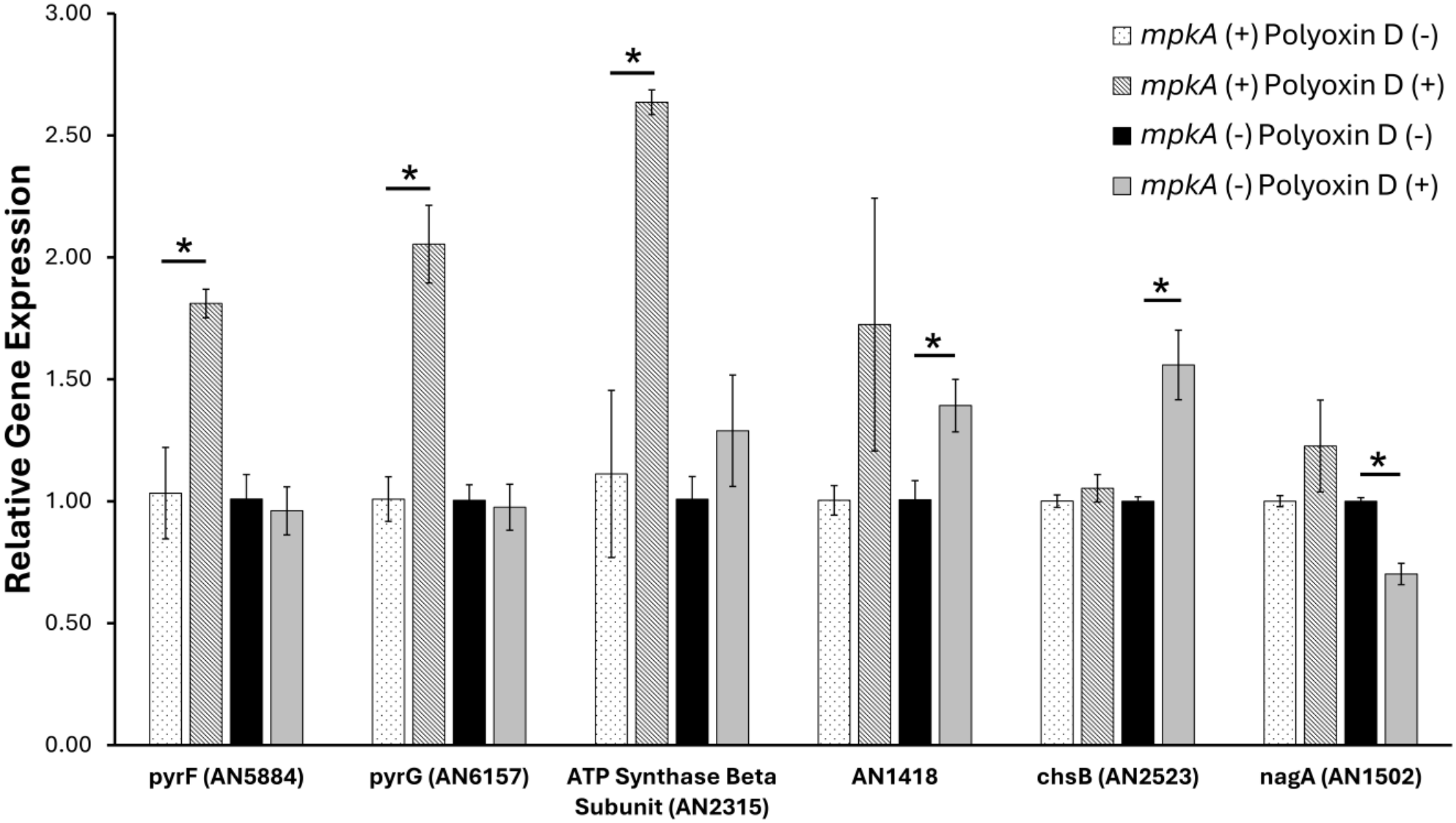
Relative gene expression results of significantly altered genes with polyoxin D treatment (* p < 0.05). Transcript levels were measured by qPCR, normalized to the histone H2B gene, and expressed relative to the no drug control of each strain. Standard error of mean is used for error bars.

### 3.4 Impact of Polyoxin D and MpkA on Stress Signaling Pathways

To characterize the initial signaling response to polyoxin D stress, DEPs and DPPs identified at the 10 min timepoint were mapped onto pathways using KEGG Mapper (Kanehisa and Sato, 2020, Kanehisa et al., 2022). The complete set of protein expression and phosphorylation changes identified are provided in the supplementary files (**Supplementary Tables S5** and **S6**). Given the importance of phosphorylation-mediated regulation in stress responses (Martín et al., 2019, Albataineh and Kadosh, 2016), we have highlighted pathways exhibiting the most prominent phosphorylation changes. Significantly regulated pathways included calcium signaling, the septation initiation network (SIN), cell wall integrity (CWI), and high osmolarity glycerol (HOG) pathways (**Figure 4**, **Table 2**, and **Table 3**) (Roy et al., 2020, Harris, 2001, Dichtl et al., 2016, Bahn, 2008, Chelius et al., 2020).

**Figure 4.**
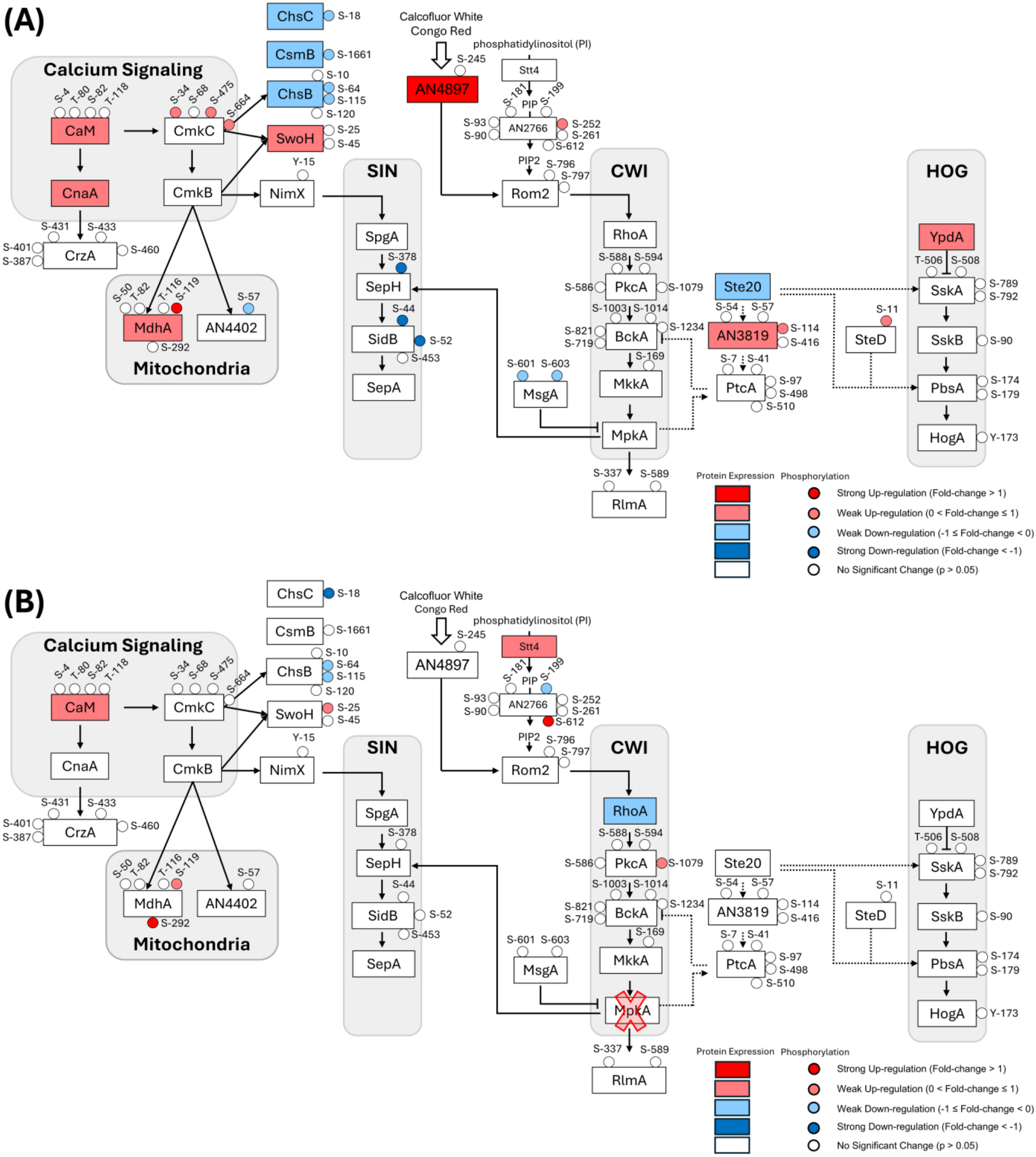
Stress response signaling diagram of DEPs and DPPs illustrating alterations in calcium signaling, septation initiation network (SIN), cell wall integrity (CWI), and high osmolarity glycerol (HOG) pathways (n = 3 for each condition). Solid arrows indicate direct interactions in *A. nidulans*. Dashed arrows indicate interactions deduced from other fungi and defined previously (Chelius et al., 2020). **(A)** 10 min DEPs and DPPs in *mpkA* (+) polyoxin D (+) vs polyoxin D (-). **(B)** 10 min DEPs and DPPs in *mpkA* (-) polyoxin D (+) vs polyoxin D (-).

**Table 2.** Differentially expressed proteins (DEPs) illustrating changes in calcium signaling, septation initiation network (SIN), cell wall integrity (CWI), and high osmolarity glycerol (HOG) pathways in *mpkA* (+) polyoxin D (+) vs polyoxin D (-) and in *mpkA* (-) polyoxin D (+) vs polyoxin D (-). Fold change values for each comparison are listed. Proteins with ‘N/A’ in fold change column were not significantly altered in that specific comparison.

| **Gene Name** | **Protein Name** | **Protein Description** | **Timepoint** | ***mpkA* (+) Fold Change** | ***mpkA* (-) Fold Change** |
|---|---|---|---|---|---|
| **Calcium Signaling** |  |  |  |  |  |
| AN2047 | CaM | Calmodulin | 10 min | 1.29 | 1.32 |
| AN8820 | CnaA | Calcineurin catalytic subunit A | 10 min | 1.07 | N/A |
| AN2047 | CaM | Calmodulin | 2 h | 1.24 | N/A |
| AN2523 | ChsB | Chitin synthase | 10 min | 0.77 | N/A |
| AN4566 | ChsC | Chitin synthase | 10 min | 0.73 | N/A |
| AN6317 | CsmB | Chitin synthase | 10 min | 0.86 | N/A |
| AN8216 | SwoH | Nucleoside-diphosphate kinase | 10 min | 1.20 | N/A |
| AN6717 | MdhA | Malate dehydrogenase | 10 min | 1.28 | N/A |
| **Cell Wall Intergrity (CWI)** |  |  |  |  |  |
| AN4897 | AN4897 | CWI cell membrane sensor | 10 min | 2.11 | N/A |
| AN4278 | Stt4 | Lipid kinase | 10 min | N/A | 1.34 |
| AN5740 | RhoA | CWI guanine nucleotide-binding protein | 10 min | N/A | 0.74 |
| **High Osmolarity Glycerol (HOG)** |  |  |  |  |  |
| AN2005 | YpdA | Histidine-containing phosphotransfer protein | 10 min | 1.26 | N/A |
| AN2067 | Ste20 | p21-activated kinase family protein | 10 min | 0.65 | N/A |

**Table 3.**
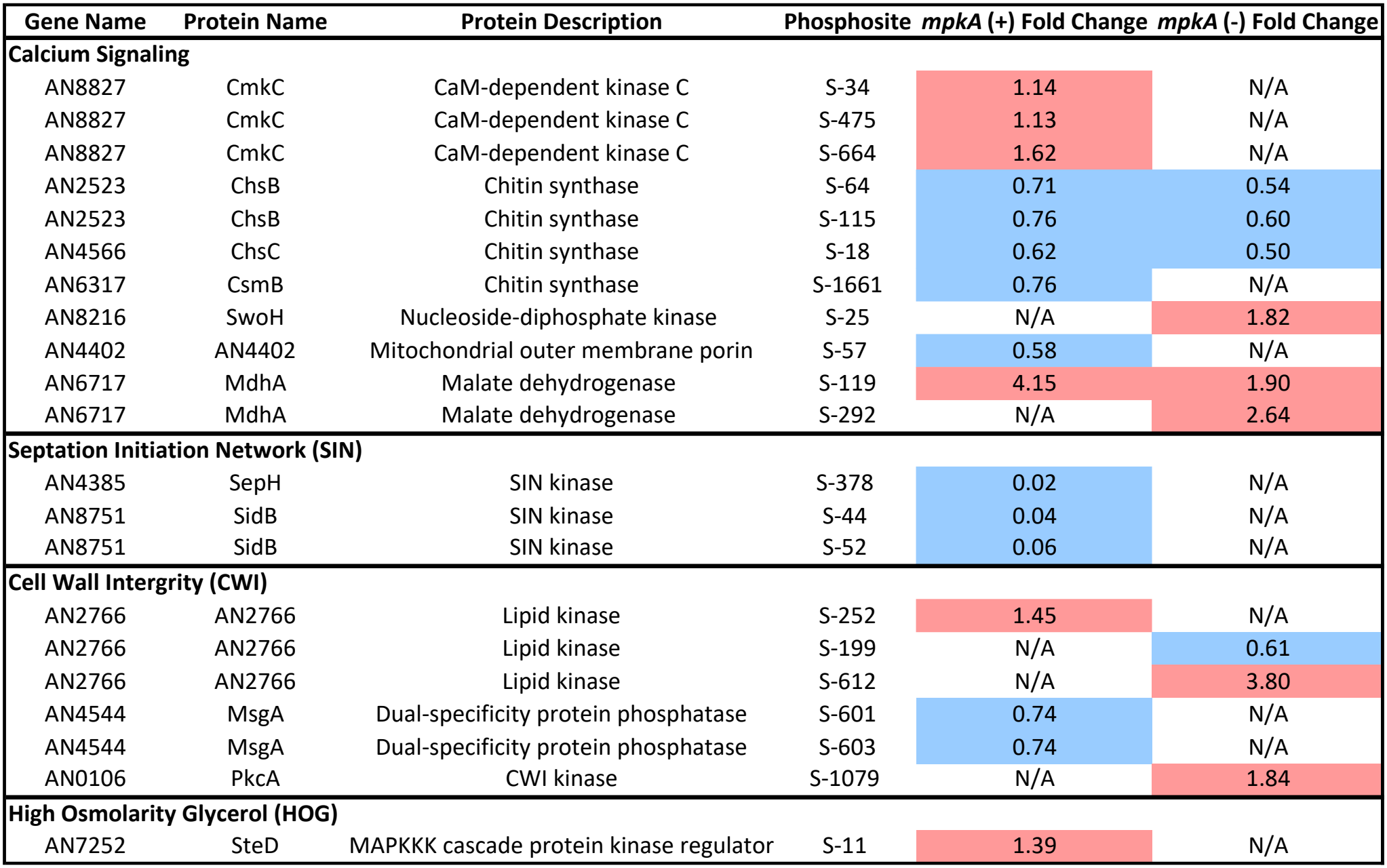
Differentially phosphorylated phosphosites (DPPs) illustrating changes in calcium signaling, septation initiation network (SIN), cell wall integrity (CWI), and high osmolarity glycerol (HOG) pathways in *mpkA* (+) polyoxin D (+) vs polyoxin D (-) and in *mpkA* (-) polyoxin D (+) vs polyoxin D (-). Fold change values for each comparison are listed. Phosphosites with ‘N/A’ in fold change column were not significantly altered in that specific comparison.

Calcium signaling was substantially regulated under polyoxin D stress in the *mpkA* (+) strain (**Figure 4A**). At the 10 min timepoint, calmodulin (CaM/AN2047) and calcineurin catalytic subunit A (CnaA/AN8820) increased in protein abundance (Kraus and Heitman, 2003, Yadav and Heitman, 2023) (**Figure 4A** and **Table 2**). Furthermore, at the 2 h timepoint, CaM abundance remained elevated (**Table 2**). Through calcium-bound CaM binding to CnaA, calcineurin signaling is activated. In *mpkA* (+), the increased abundance of CaM and CnaA suggests increased calcineurin signaling in this strain under polyoxin D stress. As additional evidence for CaM activity, the CaM-dependent kinase CmkC (AN8827) also showed increased phosphorylation on three residues (S-34, S-475, S-664), whose phosphorylation abundance increased (Joseph and Means, 2000) (**Figure 4A** and **Table 3**). Proteins in chitin metabolism and mitochondria that are connected to calcium signaling were also affected (Itani et al., 2023). Specifically, the chitin synthases ChsB, ChsC, and CsmB showed decreased protein expression (**Figure 4A** and **Table 2**) as well as decreased phosphorylation on residues ChsB S-64 and S-115, ChsC S-18, and CsmB S-1661 (**Figure 4A** and **Table 3**).

Furthermore, SwoH, which generates UTP and supports synthesis of UDP-GlcNAc, had increased protein abundance without phosphorylation changes (**Figure 4A** and **Table 2**). In the mitochondria, AN4402 S-57 had decreased phosphorylation while MdhA (AN6717) had increased protein abundance and increased phosphorylation on S-119 (**Figure 4A**, **Table 2**, and **Table 3**); AN4402 is a porin in the outer mitochondrial membrane (Itani et al., 2023) and MdhA is a malate dehydrogenase involved in TCA cycle (Flipphi et al., 2009). These mitochondrial signaling changes could be related to the whole proteome outcomes observed in mitochondrial processes, namely TCA cycle and oxidative phosphorylation (**Figure 2A**).

In the *mpkA* (-) strain, calcium signaling was no longer as significantly regulated; CaM abundance increased only in the 10 min timepoint, without any changes in calcineurin or CaM-dependent kinases (**Figure 4B** and **Table 2**). The chitin synthases and SwoH exhibited changes in phosphorylation without changes in protein abundance: ChsB S-64, S-115, and ChsC S-18 decreased in phosphorylation while SwoH S-25 increased (**Figure 4B** and **Table 3**). Mitochondrial proteins AN4402 and MdhA displayed different profiles as well. AN4402 S-57 phosphorylation change was no longer significant. MdhA abundance did not change, while phosphorylation of residues S-119 and S-292 increased (**Figure 4B** and **Table 3**).

The SIN pathway regulates septation, an important adaptation that fungi employ to survive cell wall stress (Spence et al., 2022). Phosphorylation changes in the SIN pathway occurred only in *mpkA* (+) (**Figure 4A** and **Table 3**), where SepH (AN4385) S-378, SidB (AN8751) S-44 and S-52 showed significantly decreased phosphorylation (Doan et al., 2025, Chelius et al., 2020). In fact, all three residues were almost completely dephosphorylated, signifying a substantial response. This MpkA-dependent regulation of SIN under cell wall stress is consistent with prior observations showing that MpkA transduces cell wall signals to SepH (Doan et al., 2025).

Upstream of CWI, protein abundance of cell membrane sensor AN4897 increased significantly (2.11-fold) under polyoxin D stress in the *mpkA* (+) strain (**Figure 4A** and **Table 2**). AN4897 is orthologous to *Aspergillus fumigatus* MidA, which has been shown to be essential in surviving Congo red- and calcofluor white-induced cell wall stress (Dichtl et al., 2016). Our data suggests that AN4897 could be similarly utilized in response to polyoxin D stress. AN4897 abundance did not increase in *mpkA* (-) (**Figure 4B**), suggesting an *mpkA*-dependent regulation of AN4897 protein expression. In *mpkA* (+), AN2766, a lipid kinase upstream of CWI, also had increased phosphorylation on S-252, whereas MsgA (AN4544), an inhibitory phosphatase of MpkA, showed decreased phosphorylation on S-601 and S-603 (**Figure 4A** and **Table 3**) (Malavazi et al., 2007, Son and Osmani, 2009).

In the *mpkA* (-) strain, Stt4 (AN4278), lipid kinase upstream of CWI, had increased abundance (**Figure 4B** and **Table 2**) (De Souza et al., 2013). Downstream of Stt4, on AN2766, S-199 had decreased phosphorylation while S-612 had increased phosphorylation (**Figure 4B** and **Table 3**). RhoA (AN5740), the guanine nucleotide-binding protein of the CWI pathway, had decreased abundance (**Figure 4B** and **Table 2**), while the kinase PkcA (AN0106) had increased phosphorylation on S-1079 (**Figure 4B** and **Table 3**) (Guest et al., 2004, Teepe et al., 2007, Dichtl et al., 2016).

Within the HOG pathway, YpdA (AN2005) (Bahn, 2008) had increased abundance under polyoxin D stress in *mpkA* (+) (**Figure 4A** and **Table 2**). Ste20 (AN2067) (Miskei et al., 2009), a regulator of HOG signaling, had decreased abundance (**Figure 4A** and **Table 2**), whereas SteD (AN7252) (Bayram et al., 2012), another regulatory protein, had increased phosphorylation on S-11 (**Figure 4A** and **Table 3**). In *mpkA* (-), no significant changes associated with HOG signaling were observed (**Figure 4B**).

### 3.5 Phosphoproteome Gene Ontology (GO) Analysis

Gene Ontology (GO) enrichment analysis facilitates the interpretation of large-scale proteomics datasets by identifying overrepresented biological processes among differentially regulated proteins (Carnielli et al., 2015). To extend our analysis beyond the stress response pathways examined previously, we performed GO analysis of the DPPs to identify additional biological processes and signaling networks that are affected (**Figure 5** and **Supplementary Table S8**).

**Figure 5.**
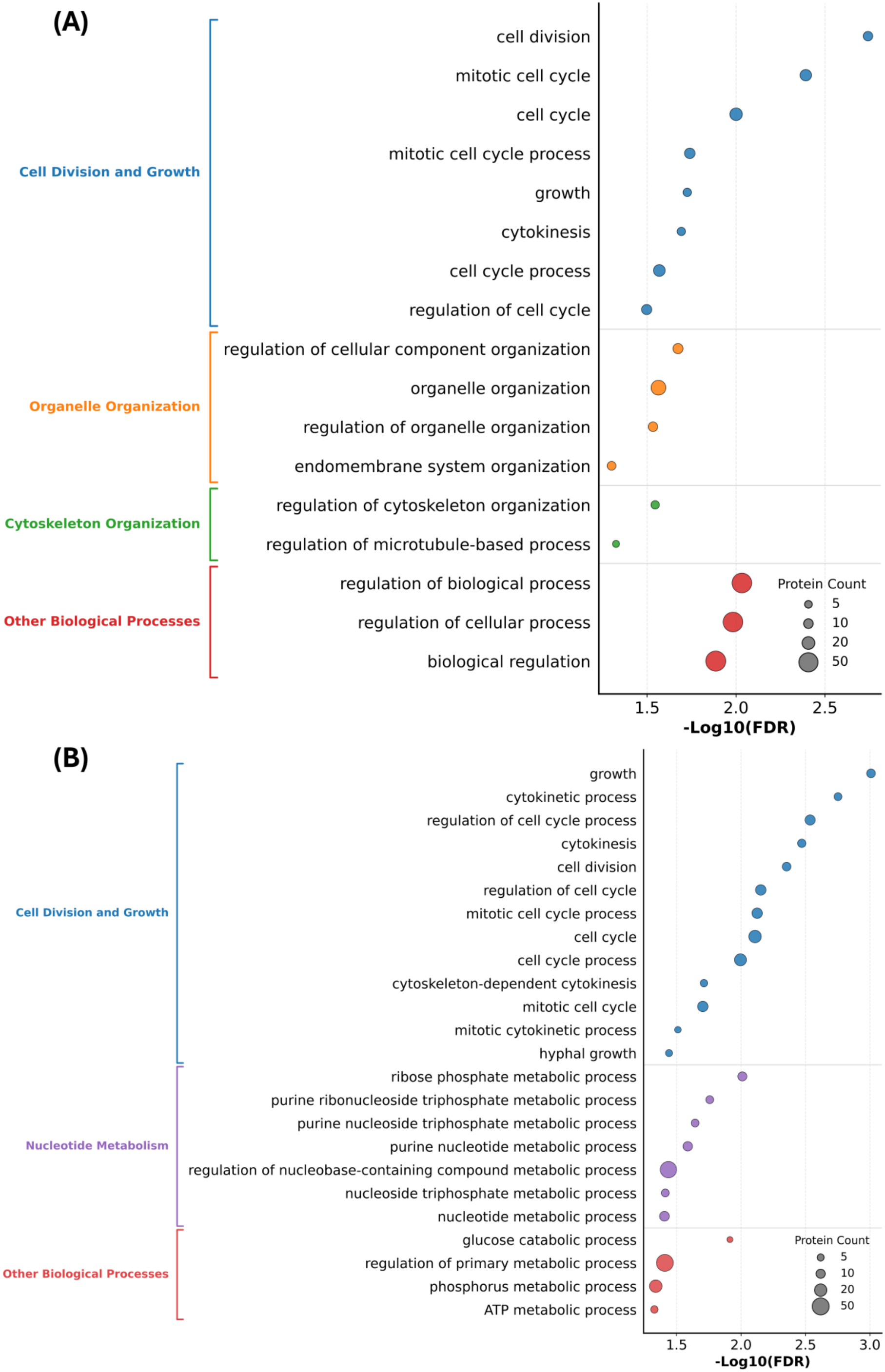
Dot plot of biological process gene ontology (GO) analysis of DPPs. **(A)** DPPs in *mpkA* (+) polyoxin D (+) vs polyoxin D (-). **(B)** DPPs in *mpkA* (-) polyoxin D (+) vs polyoxin D (-).

In the *mpkA* (+) strain, DPPs were enriched in biological processes associated with cell division and growth, organelle organization, and cytoskeleton organization (**Figure 5A**). These processes are associated with substantial bioenergetic demands, as cell division and growth require energy to support biosynthesis and hyphal extension, while organelle organization and cytoskeletal remodeling involve energy-dependent processes such as vesicular trafficking and microtubule dynamics (Kueh and Mitchison, 2009, Heaton et al., 2016). The enrichment of these processes among DPPs suggests that phosphorylation-dependent regulation extends beyond stress signaling to cellular processes associated with growth and organization. Notably, these phosphorylation changes coincide with the increased abundance of proteins involved in glycolysis, the TCA cycle, and oxidative phosphorylation observed in the *mpkA* (+) strain (**Figure 2A**). Together, these findings suggest coordinated changes in energy metabolism and the regulation of energy-dependent cellular processes during chitin synthesis inhibition.

In the *mpkA* (-) strain, DPPs were enriched in biological processes associated with cell division and growth, nucleotide metabolism, glucose catabolic process, and ATP metabolic process (**Figure 5B**). The enrichment of glucose catabolic process, ATP metabolic process, and nucleotide metabolism is particularly notable in the context of the changes observed in the metabolic pathways of this strain (**Figure 2B**). While the TCA cycle and electron transport chain were weakly to moderately downregulated, phosphorylation changes were enriched in processes associated with carbohydrate catabolism and ATP metabolism. This suggests that, in the absence of MpkA, phosphorylation-dependent regulation may contribute to metabolic adaptation to chitin synthesis inhibition alongside changes in protein abundance.

Together, these findings highlight the involvement of phosphorylation-dependent regulation in energy metabolism and energy-dependent processes during chitin synthesis inhibition. The distinct enrichment profiles between the two strains further suggest that MpkA influences how these processes are regulated. Specifically, MpkA status appears to influence not only the abundance of proteins involved in energy metabolism but also the phosphorylation-dependent regulation of associated cellular processes.

### 3.6 Impact of Polyoxin D and MpkA on ATP Levels

Given that ATP-related processes were affected in both the proteomic and phosphoproteomic analyses following polyoxin D treatment, we next investigated whether these changes were accompanied by alterations in overall ATP levels. To this end, we measured total ATP levels in the *mpkA* (+) and *mpkA* (-) strains under polyoxin D stress (**Figure 6**).

**Figure 6.**
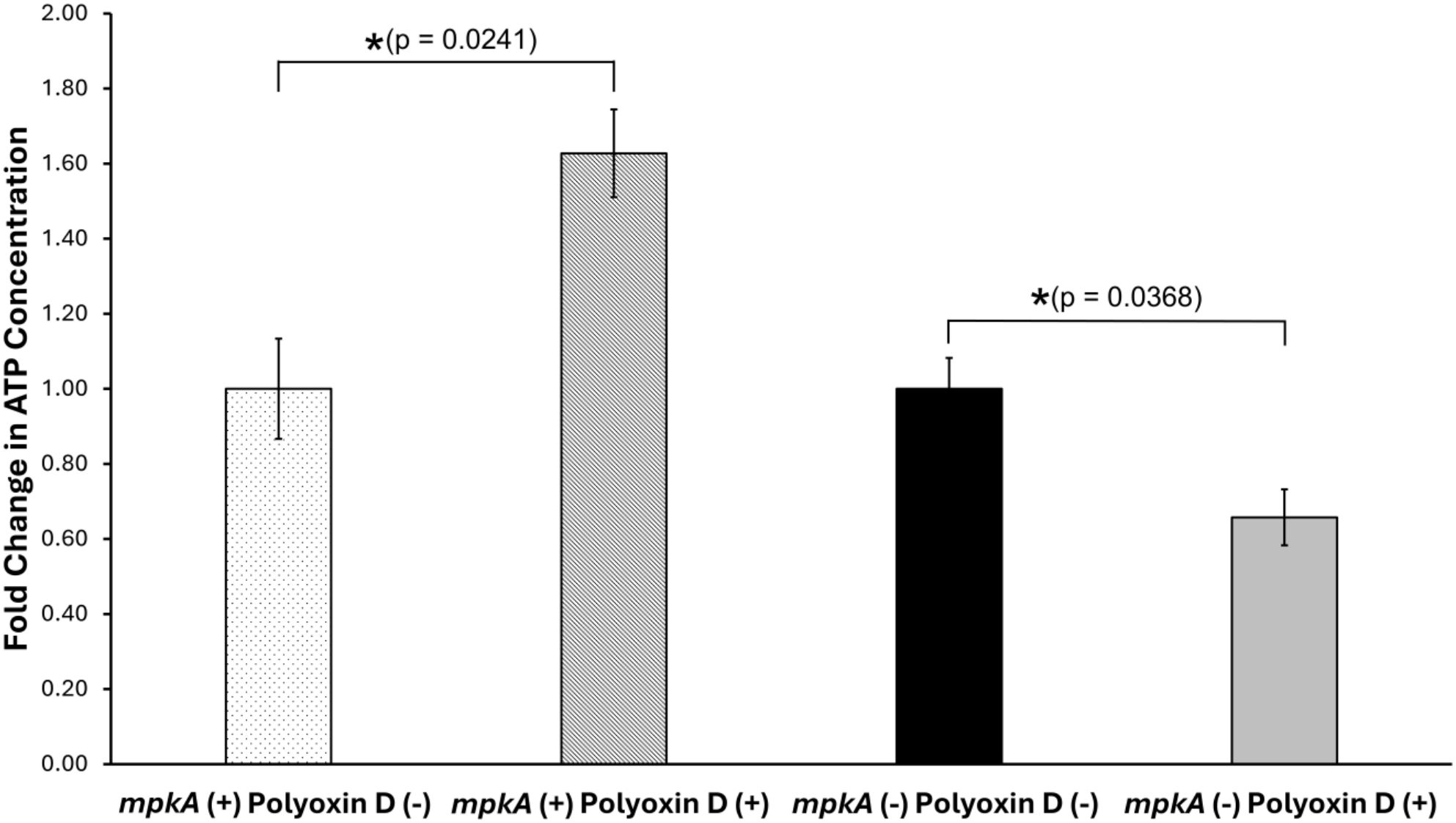
Fold change in ATP concentration measured across conditions, with n = 3 for each case (* p < 0.05). Luminosity measurements corresponding to ATP concentration were obtained and normalized to biomass by dividing luminosity readings with dry cell weight (DCW) measurements. For each case, normalized ATP measurements were then divided by strain-matched measurements in the polyoxin D (-) case to get fold changes (Standard error of mean is used for error bars).

In the *mpkA* (+) strain, ATP levels increased to 1.6-fold following polyoxin D treatment (**Figure 6**). This increase was consistent with our whole-proteome pathway analysis, which revealed upregulation of several metabolic pathways associated with energy production, including glycolysis, the TCA cycle, the electron transport chain, and ATP synthesis (**Figure 2A**). The coordinated upregulation of these pathways suggests an increase in metabolic activity directed toward ATP generation during chitin synthesis inhibition. Thus, the observed increase in ATP levels support an enhanced capacity for energy production in response to polyoxin D stress.

In contrast, in the *mpkA* (-) strain, ATP levels decreased to 0.66-fold following polyoxin D treatment (**Figure 6**). This reduction was consistent with the whole-proteome pathway analysis, which showed no significant changes in glycolysis, weak downregulation of the TCA cycle, and moderate downregulation of electron transport chain (**Figure 2B**). These changes suggest that the absence of MpkA compromises the metabolic response to polyoxin D stress, potentially limiting the capacity to maintain ATP production under conditions of polyoxin D stress.

## 4 Discussion

In filamentous fungi, MpkA is well established as a key mediator of cell wall stress signaling (Fujioka et al., 2007, Yoshimi et al., 2015, Valiante et al., 2008), yet knowledge of its role in the response to chitin synthesis inhibition has been limited. Given that chitin is an essential structural component of the fungal cell wall, defining the role of MpkA under this stress is important for understanding both the biology of the cell wall stress response and the vulnerabilities that chitin-targeting drugs could exploit (Garcia-Rubio et al., 2019, Gow, 2025, Ibe and Munro, 2021, Ruiz-Herrera and San-Blas, 2003). In this study, we address this limitation by investigating the role of MpkA in responding to the chitin synthesis inhibitor, polyoxin D. Using proteomic and phosphoproteomic analyses, we show that MpkA coordinates chitin metabolism, central energy metabolism, and stress signaling during polyoxin D perturbation.

Since polyoxin D inhibits chitin synthases, alterations in chitin metabolism were expected during the cell’s stress response to this perturbation. However, we found that these alterations were dependent on MpkA status. In *mpkA* (+), the chitin synthases ChsB and ChsC were strongly down-regulated (**Figure 2A**). Previous studies have identified that echinocandin stress leads to increased expression of chitin synthases (Fortwendel et al., 2010, Ries et al., 2017), but none have looked at expression of these enzymes during chitin synthesis inhibition. Since polyoxin D directly inhibits chitin synthases, it is possible that the cell reduces their abundance to alter susceptibility to the drug. Moreover, in *mpkA* (+), pathways that supply the chitin synthase substrate were up-regulated, including PRPP synthesis, UTP synthesis, and UDP-GlcNAc synthesis (**Figure 2A**). Furthermore, qPCR analysis revealed that gene expression of UTP synthesis enzymes *pyrF* and *pyrG* are strongly induced by polyoxin D in *mpkA* (+) (**Figure 3**). Since polyoxin D is a structural analog that competes with UDP-GlcNAc for the chitin synthase active site (Endo and Misato, 1969, Tatsuno et al., 1997), increasing the capacity to synthesize the chitin synthase substrate could represent a mechanism to out-compete the inhibitor. In *mpkA* (-), the coordinated regulation of the drug target and up-stream pathways was largely absent (**Figure 2B**), indicating that *mpkA* is a mediator for this response in chitin metabolism.

Remodeling of central energy metabolism was also expected, given that chitin biosynthesis draws on central metabolic pathways for its precursors (Brauer et al., 2023, Fang et al., 2013). Notably, these alterations also depended on *mpkA* status. In the *mpkA* (+) strain, polyoxin D exposure resulted in up-regulation of glycolysis, TCA cycle, electron transport chain and ATP synthesis (**Figure 2A**). In contrast, in the *mpkA* (-) strain, glycolysis was not significantly regulated while some TCA-cycle enzymes were weakly downregulated and the electron transport chain was moderately downregulated (**Figure 2B**), suggesting a reduction in oxidative phosphorylation capacity. The MpkA-dependent upregulation of central energy metabolism might serve dual roles. First, chitin synthesis branches from glycolysis at fructose-6-phosphate and consumes acetyl-CoA, glutamine, and UTP (Brauer et al., 2023, Fang et al., 2013). Thus, up-regulation of glycolysis, TCA cycle, and UTP synthesis would support chitin precursor supply. Second, increased capacity for energy production may support other cellular processes associated with the response to polyoxin D stress. Consistently, GO analysis of DPPs in the *mpkA* (+) strain revealed enrichment of processes associated with cell division, growth, organelle organization, and cytoskeleton organization (**Figure 5A**). These processes have substantial energetic requirements and are closely interconnected with central metabolism (Evers et al., 2021, Heaton et al., 2016, Kueh and Mitchison, 2009). Therefore, the upregulation of central energy metabolism may also be required to meet the energetic demands of these cellular processes as part of a broader stress response to chitin synthesis inhibition.

Phosphoproteomic analysis identified calcium signaling response to be substantially regulated during polyoxin D stress in an MpkA-dependent manner. In *mpkA* (+), calmodulin (CaM) and calcineurin catalytic subunit (CnaA) increased in protein abundance at 10 min following polyoxin D stress (**Figure 4A**), suggesting increased calcineurin signaling. Furthermore, CaM abundance remained elevated at 2 h (**Table 2**) and CaM-dependent kinase CmkC displayed increased phosphorylation on three residues at 10 min (**Figure 4A**). In *mpkA* (-), calmodulin expression was only elevated at 10 min and no other changes in calcium signaling were observed (**Figure 4B** and **Table 2**). Previous work demonstrated that the chitin synthase inhibitor nikkomycin Z displays enhanced activity against *A. fumigatus* when calcineurin is non-functional (Steinbach et al., 2007). Our finding further supports a role for calcium and calcineurin signaling in the stress response to chitin synthesis inhibition. Calcineurin signaling has also been demonstrated to influence mitochondrial number and function in *A. nidulans*, where loss of CnaA reduces mitochondrial number and respiration rate (Colabardini et al., 2014). This suggests that calcineurin signaling could mediate cellular energy levels through its effect on mitochondria. Given that we observed calcineurin signaling and central energy metabolism to be regulated during polyoxin D stress, we sought to know how the fungal cell’s ATP levels are affected under the perturbation and the role of MpkA in this response.

We found that polyoxin D increased ATP levels to 1.6-fold in *mpkA* (+) and contrastingly decreased ATP levels to 0.66-fold in *mpkA* (-) (**Figure 6**). These changes in ATP levels further support the alterations in metabolic pathway investigated through our systems-level analyses. Specifically, in *mpkA* (+), we observed that polyoxin D up-regulated protein expression in central energy metabolism (**Figure 2A**). Furthermore, qPCR analysis revealed that gene expression of ATP synthase catalytic beta subunit (AN2315) is strongly induced by polyoxin D in *mpkA* (+) (**Figure 3**). Both findings could explain the increased ATP levels in this strain. Furthermore, since calcineurin expression was also increased in this strain (**Figure 4A**), it is possible that increased calcineurin signaling led to increased mitochondrial number, which would explain the higher expression of TCA cycle and oxidative phosphorylation enzymes found in our proteomic analysis and, ultimately, the increased ATP levels. In the proteomic analysis of *mpkA* (-), we observed that polyoxin D stress did not alter glycolysis, but TCA cycle was weakly and electron transport chain was moderately downregulated (**Figure 2B**). Thus, the decreased ATP levels in this strain could be due to the cell’s inability to activate central metabolism during the stress response. These results suggest that MpkA mediates ATP homeostasis during polyoxin D stress through activation of central metabolism and possibly through activation of calcium-calcineurin signaling.

## 5 Conclusion

To the best of our knowledge, this is the first systems-level analysis of MpkA function during chitin synthesis inhibition, and it positions MpkA as a key mediator of chitin metabolism, central energy metabolism, and stress signaling pathways during polyoxin D perturbation. These findings suggest that the fungal response to cell wall stress extends beyond transcriptional reprogramming of cell wall biosynthetic genes to include coordinated regulation of metabolic pathways and energy homeostasis. Since MpkA and the CWI pathway are highly conserved across the fungal kingdom, the MpkA-dependent processes identified here, such as responses in chitin metabolism, central energy metabolism, calcium signaling, and SIN, represent candidate mechanisms that may also operate in pathogenic species. This raises the possibility that combining chitin synthase inhibitors with agents that disrupt these mechanisms could enhance antifungal efficacy and limit adaptive resistance, an approach that may be particularly valuable alongside existing therapeutic strategies. More broadly, the proteomic and phosphoproteomic datasets generated here provide a resource for identifying new MpkA substrates and cell wall stress-response targets, which may eventually guide improvements in fungal strain engineering and clinical management of mycoses.

## Statements

### Data availability statement

The original contributions presented in the study are included in the article/supplementary material. Through the MassIVE partner repository, the raw MS data were uploaded to the ProteomeXchange Consortium with the dataset identifier MSV000104493 (Deutsch et al., 2026, Wang et al., 2018). Further inquiries can be directed to the corresponding author.

### Author contributions

PU: Writing – original draft, Investigation, Methodology, Formal analysis, Data curation, Validation, Visualization, Writing – review & editing. JL: Conceptualization, Investigation, Methodology, Formal analysis, Data curation, Validation, Visualization, Writing – review & editing. SE: Writing – review & editing, Methodology. AD: Writing – review & editing. WH: Writing – review & editing. RS: Writing – review & editing. SH: Supervision, Project administration, Writing – review & editing. MM: Supervision, Conceptualization, Investigation, Funding acquisition, Project administration, Writing – review & editing.

## Acknowledgments

Peptide samples were analyzed using a timsTOF Pro2 mass spectrometer at the Molecular Characterization and Analysis Complex (MCAC), University of Maryland, Baltimore County (UMBC).

## Generative AI statement

The author(s) declared that generative AI was not used in the creation of this manuscript.

Any alternative text (alt text) provided alongside figures in this article has been generated by Frontiers with the support of artificial intelligence and reasonable efforts have been made to ensure accuracy, including review by the authors wherever possible. If you identify any issues, please contact us.

