## Supplementary Material for "Proteomic Analysis of *Aspergillus nidulans* Under Chitin Synthesis Inhibition Characterizes MpkA-dependent Energy Metabolism and Stress Signaling"

**†These authors share first authorship**

***Correspondence:** Mark R. Marten, marten@umbc.edu



### Supplementary Figures

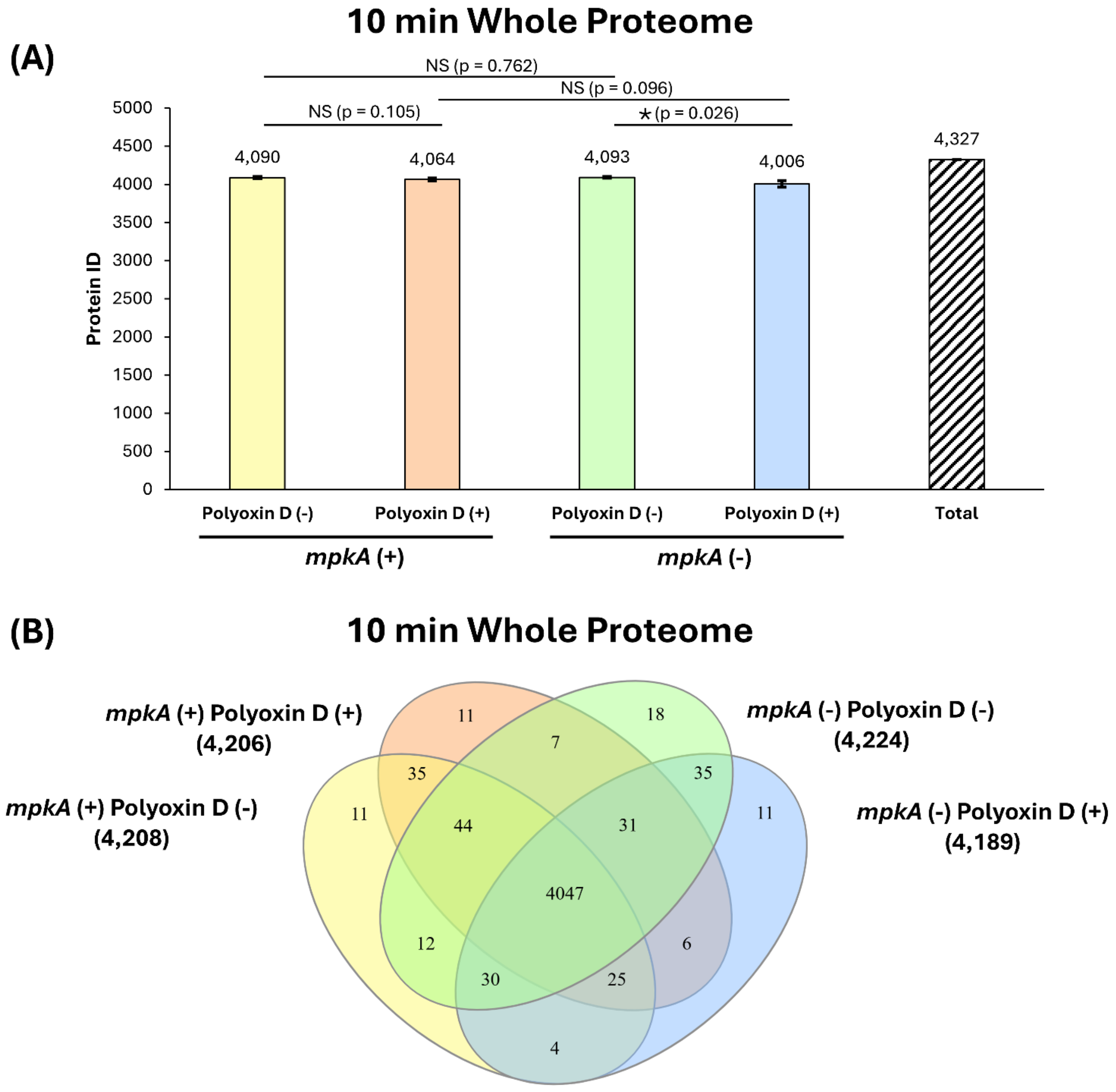



**Figure S1.** 10-min whole proteome coverage across all conditions (n = 3 for each condition). **(A)** Average number of identified proteins across all conditions and total number of identified proteins (Standard deviation is used for error bars). **(B)** Venn diagram displaying overlap between identified proteins across all conditions.

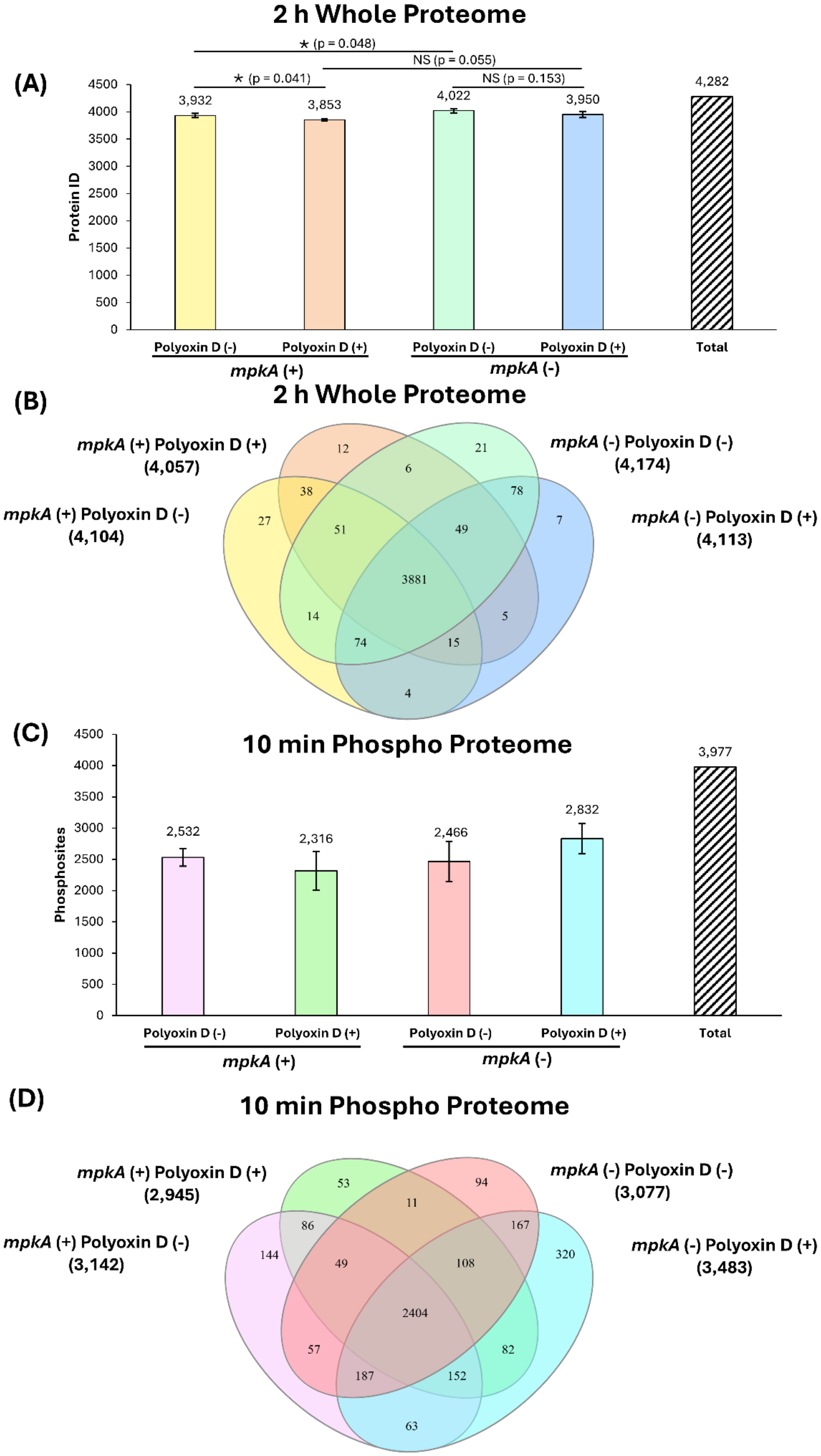


(A)
2 h Whole Proteome
* (p = 0.048)
NS (p = 0.055)
* (p = 0.041)
NS (p = 0.153)
Protein ID
4500
4000
3500
3000
2500
2000
1500
1000
500
0
3,932
3,853
4,022
3,950
4,282
Polyoxin D (-)
Polyoxin D (+)
Polyoxin D (-)
Polyoxin D (+)
Total
*mpkA* (+)
*mpkA* (-)
(B)
2 h Whole Proteome
*mpkA* (+) Polyoxin D (+) (4,057)
*mpkA* (-) Polyoxin D (-) (4,174)
*mpkA* (+) Polyoxin D (-) (4,104)
*mpkA* (-) Polyoxin D (+) (4,113)
12
21
6
38
78
27
51
49
7
3881
14
5
74
15
4
(C)
10 min Phospho Proteome
Phosphosites
4500
4000
3500
3000
2500
2000
1500
1000
500
0
2,532
2,316
2,466
2,832
3,977
Polyoxin D (-)
Polyoxin D (+)
Polyoxin D (-)
Polyoxin D (+)
Total
*mpkA* (+)
*mpkA* (-)
(D)
10 min Phospho Proteome
*mpkA* (+) Polyoxin D (+) (2,945)
*mpkA* (-) Polyoxin D (-) (3,077)
*mpkA* (+) Polyoxin D (-) (3,142)
*mpkA* (-) Polyoxin D (+) (3,483)
53
94
11
86
167
144
49
108
320
2404
57
82
187
152
63

**Figure S2**. 2-hr whole proteome and 10-min phosphoproteome coverage across all conditions (n = 3 for each condition). **(A)** Average number of identified proteins across all conditions and total number of identified proteins (Standard deviation is used for error bars). **(B)** Venn diagram displaying overlap between identified proteins across all conditions. **(C)** Average number of identified phospho-sites across all conditions and total number of identified phospho-sites (Standard deviation is used for error bars). **(D)** Venn diagram displaying overlap between identified phospho-sites across all conditions.

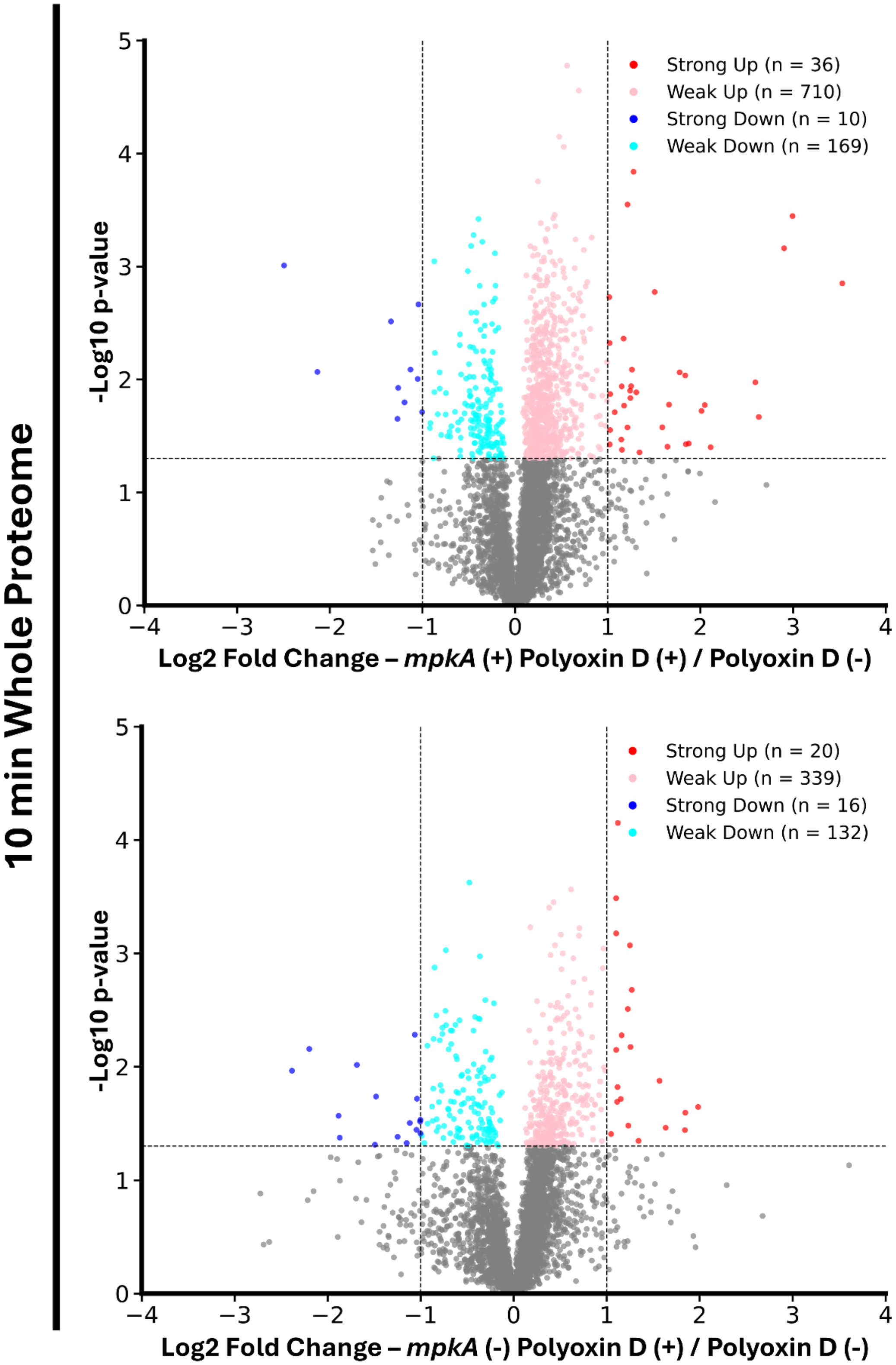


**Figure S3.** Volcano plot analyses of differentially expressed proteins (DEPs) from 10-min timepoint, comparing polyoxin D (+) to polyoxin D (-) in *mpkA* (+) (top) and *mpkA* (-) (bottom).
